# A potential method of reducing airborne infection by SARS-CoV-2 using sodium hypochlorite

**DOI:** 10.64898/2026.12.15.774390

**Authors:** Christopher Chapman, Myles Dakin, Andrew D. Davidson, Richard Aspinall

## Abstract

**Introduction:** The key mechanism of transmission of SARS-Cov-2 is via airborne droplets, and to combat their spread, most current techniques involve either a barrier or highly toxic chemicals such as formaldehyde. As such there remains a need for interventions that reduce infectious virus in shared spaces which does not damage the respiratory epithelium.

**Methods:** Exposure of SARS-CoV-2 to defined low concentrations of sodium hypochlorite in isotonic saline was used to characterise the anti-viral properties of this specific formulation and assessed by a 96 hour virus infection viability assay using VeroE6/TMPRSS2 cells. In parallel, human lung A549 cells were exposed to similar ranges of the hypochlorite solution in the presence or absence of appropriate organic load to indicate lung epithelial cell tolerability to this formulation.

**Results:** Exposure assays showed SARS-CoV-2 infectivity was reduced in a concentration-dependent manner. With infection being totally suppressed at concentrations above 2.7 mM. The infection viability assay saw hypochlorite was capable of restoring the viability of VeroE6/TMPRSS2 cells at a greater rate than commercial anti-viral treatments such as remdesivir. Lung epithelial cell testing revealed the cytotoxicity profile of hypochlorite in isotonic saline, with marked differences between the presence and absence of organic load. This assay indicated the solution was capable of reducing viral infection by 100% at the same concentrations that were tolerable to A549 cells.

**Discussion:** The data indicates that carefully controlled, aerosolised hypochlorite–based solutions could reduce airborne infection risk by inactivating virus before contact with susceptible airway cells. Combining this effect with previously demonstrated anti-inflammatory effects of hypochlorite solutions suggests that the impact upon a patient would be dramatic. Lastly, this approach may be applicable to other membrane-bound viruses that rely on exposed protein receptors for host-cell entry.

## Introduction

Solutions of sodium hypochlorite have been used as a disinfectant since the 18^th^ century and have been shown to have broad-spectrum activity against bacteria, viruses, fungi and prions, and as such has been used extensively in healthcare settings (1). However, therapeutic applications are often not adequately defined in publications. Variables including concentration, pH, buffering agents, storage conditions and production details all influence the equilibrium between hypochlorous acid (HOCl), the less active hypochlorite ion (OCl^−^), and the formation of toxic and ineffective chlorate ions (ClO_3_^-^), this has resulted in contradictory findings (2, 3).

In its use as an industrial disinfectant, sodium hypochlorite solutions are used over a range of concentrations, consequently it is frequently named as a cause of respiratory issues amongst individuals involved in cleaning (4, 5). Despite these findings a recent study suggested that hypochlorite vapour could be well accepted, suggesting that it could be used to prevent viral transmission. Such an approach, using airborne sodium hypochlorite vapour to neutralise an aerosolised virus such as SARS-CoV-2 could be of major benefit via reducing the potential numbers of actively infective virions in the atmosphere (1). Of particular interest is the effect of organic load on hypochlorite, where any organic matter present nearby will also act as a target. As such, organic load can reduce the direct effectiveness of hypochlorite-based compounds (6). The type of organic matter is also key to hypochlorite performance, as some organic molecules confer different levels of hypochlorite inhibition indicating organic load concentration and composition to be significant confounding variables (7).

Although we touch our faces on average 50 times per hour (8), enabling the transmission of potentially infectious organisms from inanimate surfaces into the body, the dominant form of respiratory virus transmission is considered to be through the airborne route (9). Infected individuals produce virus particles contained within aerosol particles whose size may vary, with the majority less than 5µm, and some less than 1µm, which can persist in the air and infect individuals at least 2 meters away (9). When inhaled these particles can set down in the respiratory tract at different areas, with larger particles being deposited in the upper airway and smaller particles reaching deeper into the lungs. Human to human transmission of the SARS-CoV-2 virus was mainly considered to be via the airborne route with infection following inhalation of as little as 200 virions (10). The nasal cavity is the main site of infection initially, with the virus entering the epithelial cells via an interaction between its spike protein and the ACE-2 receptor on the human cell. Further infection of the lungs is thought to occur following replication and release of virions into the pharynx as an aerosol and this is taken then taken deeper into the lung.

This prompted questions about whether there was a concentration of sodium hypochlorite which would be effective against SARS-CoV-2 without producing an adverse effect on the epithelial cells lining the nasopharyngeal passage. The following experiments were carried out to determine the appropriate concentration of sodium hypochlorite which would achieve this effect.

## Materials and Methods

### Anti-viral assay

Sodium hypochlorite pentahydrate (Fujifilm Wako, 199-17215) was combined with distilled water, and an appropriate mass of sodium chloride was combined to render the solution to an isotonic state. A range of sodium hypochlorite concentrations were mixed with SARS-CoV-2 B.1 lineage clinical isolate (REMRQ0001, (11)) and incubated at room temperature for 5 minutes. The hypochlorite was removed via microdialysis (3.5K MWCO, Cat No. 88262, Pierce™, ThermoFisher) against minimal essential media (MEM, Eagle’s minimal essential medium with GlutaMAX, Cat No: 41090-028, Gibco™, ThermoFisher supplemented with 0.1 mM NEAA and 2% FBS) for 2 hours, 50 µL aliquots were then used to infect VeroE6/TMPRSS2 (CRL-1586, NIBSC, (12)) cells previously plated into 96 well flat-bottomed plates, and incubated at 37°C for 1 hour. Controls included virus not exposed to sodium hypochlorite, or virus preincubated with a commercial nanobody raised against the spike protein (Sb#15) for 1 hour at 37°C prior to infection.

After the incubation the cells were washed with MEM. Wells without sodium hypochlorite or nanobody were washed with MEM containing the RNA polymerase inhibitor remdesivir (Cat No: CAY30354-50 Cayman Chemical, Cambridge Bioscience; in 100% DMSO). At 18 hours post infection the cells were fixed in 4% paraformaldehyde in phosphate buffered saline (PBS) and stained with the nuclear stain DAPI (Sigma-Aldrich), a monoclonal antibody against the SARS-CoV-2 nucleocapsid protein (N) (1:2000 dilution; 200-401-A50, Rockland) and Alexa Fluor-conjugated secondary antibody (ThermoFisher). Samples were then analysed to determine the number of infected cells and the total number of cells using the ImageXpress Pico automated imaging system (Molecular Devices). Using the 10X objective images of 9 fields were stitched covering the central 50% of the well, then analyzed for virus infected cells using Cell Reporter Xpress software (Molecular Devices). The cell number was determined by automated counted of DAPI stained nuclei and infected cells were identified as those cells in which positive N staining was detected associated with nuclear DNA staining. The percentage of infected cells relative to control wells infected with virus and infection media only were calculated and variable slope non-linear fit curves were assigned using GraphPad Prism v8.4.3.

### Infection Rescue Assay

100 µL of SARS-Cov-2 was exposed to hypochlorite following the same protocol as above, 10 µL was diluted 1:20 in MEM and used to infect VeroE6/TMPRSS2 cells for 1 hour at 37°C (MOI of ∼ 0.025). The same concentration of virus without hypochlorite exposure was used to infect VeroE6/TMPRSS2 cells for 1 hour at 37°C. After incubation the virus inoculum was removed and replaced with MEM alone (hypochlorite wells) or MEM containing remdesivir at various concentrations (non-hypochlorite wells). In parallel the same procedure was carried out in duplicate except using media only with no virus added. At 96 hours post-infection cell viability was assessed using an MTT viability assay (Cat No. M-5655 Sigma-Merck).

### A549 cell viability assay

A549 lung epithelial cells (13) previously plated onto 96 well plates were washed with sterile 0.9% saline. Either hypochlorite solution alone or media containing the hypochlorite solution and 10% foetal calf serum was added to the wells and incubated for 5 minutes, after which the supernatant removed and replaced with fresh growth media. After 1 hour of incubation cell viability was calculated using resazurin according to the manufacturer’s instructions (Sigma-Aldrich, Merck-R7017). The mean percentage viability for all four biological replicates was then plotted against the hypochlorite concentration. This was analysed using the Boltzmann sigmoidal curve function in GraphPad Prism v11.1.0 and the 50% inhibitory concentration (IC_50_) value calculated.

## Results

### Hypochlorite has antiviral properties at a range of low concentrations

A baseline for anti-viral activity was established using either remdesivir or a commercial nanobody. Figure 1 shows the dose-response curves obtained with remdesivir with the results indicating it was able to reduce infection with an IC_50_ of 7.95 µM. Cytotoxicity only occurred when remdesivir concentrations were above 20 µM (CC_50_ >20 µM). Figure 2 shows the dose response curves with the commercial nanobody with no reductions in infection occurring below 10 ng/mL. The nanobody demonstrated an IC_50_ of 226 ng/mL, and cytotoxicity was only seen at concentrations above 1000 ng/mL (CC_50_ >1000 ng/mL).

**Figure 1.**
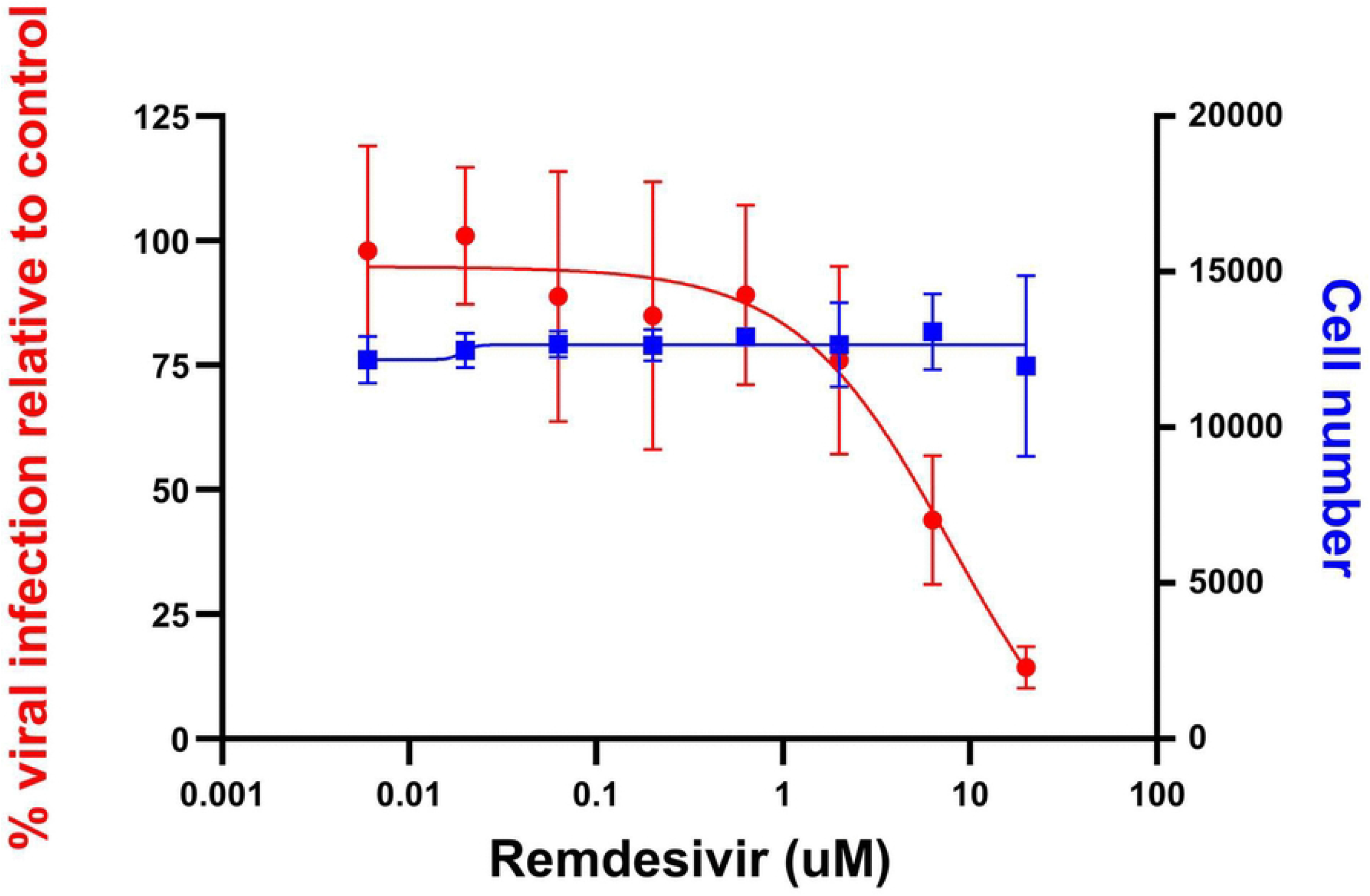
SARS-CoV-2 Antiviral Assay against remdesivir 18 hours post-infection (•-% infection of cells relative to no virus controls, ▪-Cell number).

**Figure 2.**
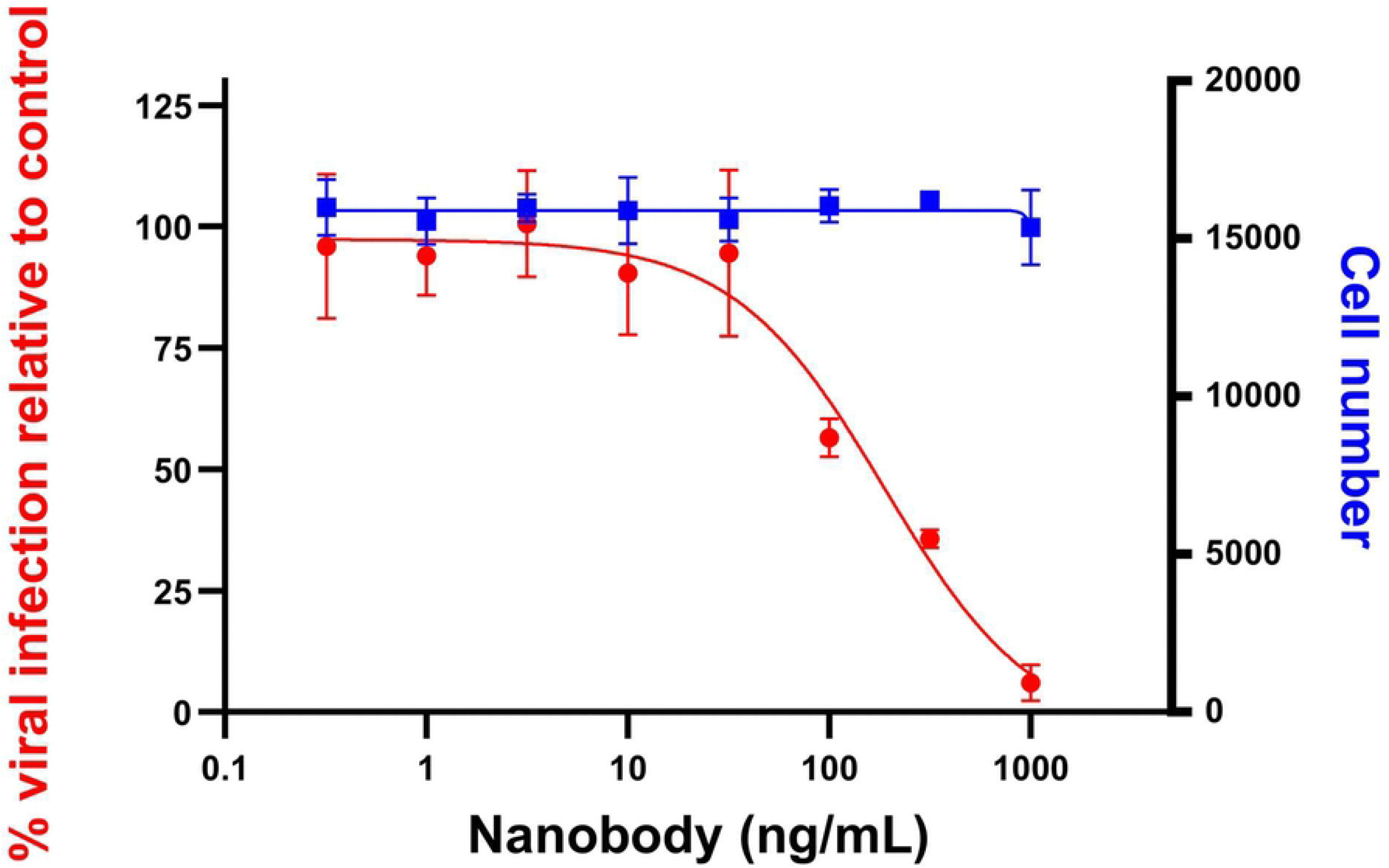
SARS-CoV-2 antiviral assay against commercial nanobody (•-% infection of cells relative to no virus controls, ▪-Cell number).

### A concentration of sodium hypochlorite which has antiviral properties without inducing toxicity in epithelial cells

The effect of pre-exposing SARS-CoV-2 to hypochlorite in saline on viral infectivity are shown in Figure 3 and revealed a dose-dependent reduction in viral infection of VeroE6/TMPRSS2 cells after direct exposure of the virus to the formulation. 18 hours after the initial infection there was a marked reduction in infected cells at the lowest concentration tested, 0.59 mM, where less than 25% of the cells were infected (Figure 3). This was reduced to no detectable infection above 2.77 mM, however this was concurrent with increasing cytotoxicity, with the viability lowering to 50% when exposed to a hypochlorite concentration of 8.06 mM. The lowest viability was recorded at the highest concentration tested (<50% viability at 10.5 mM).

**Figure 3.**
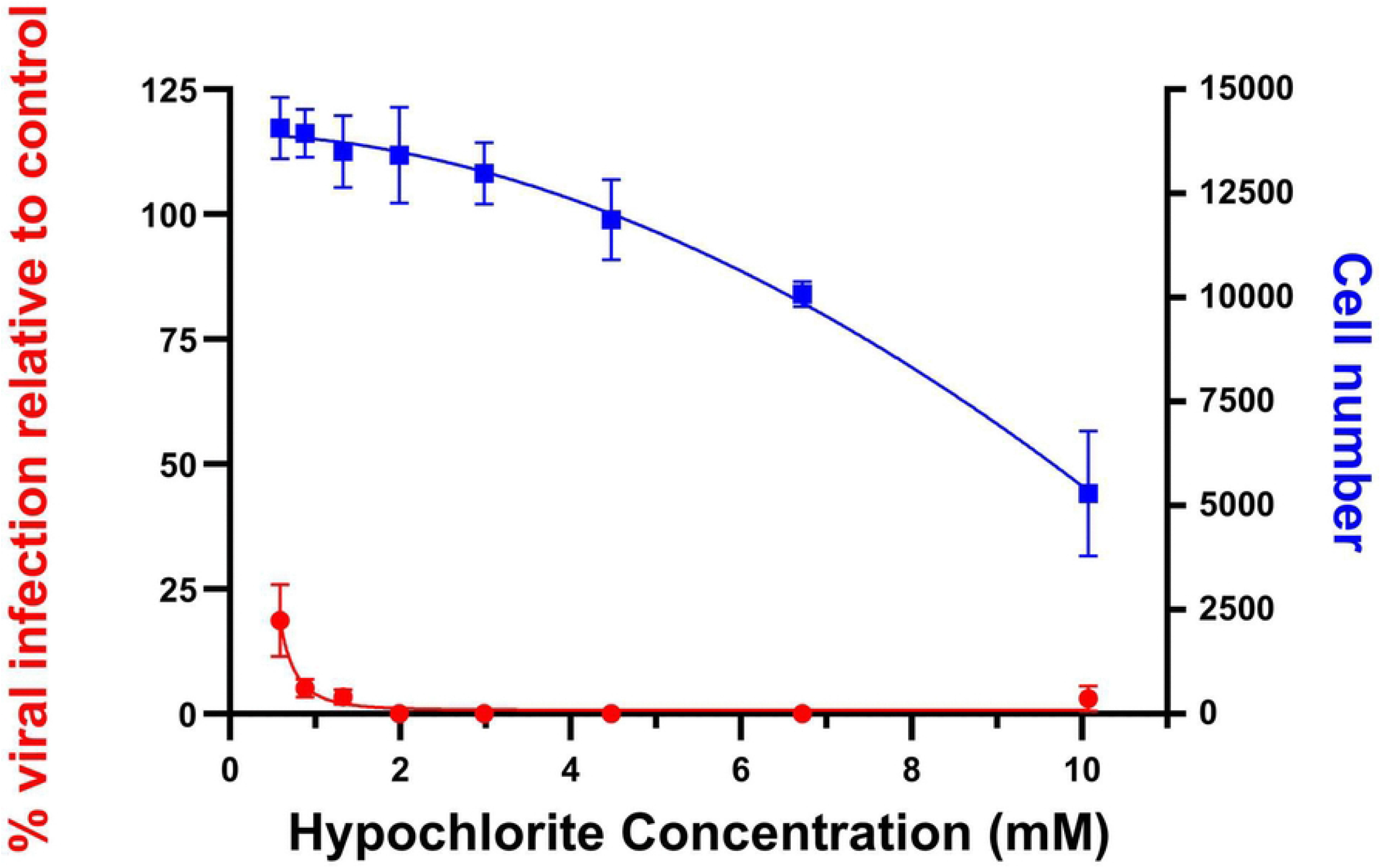
SARS-CoV-2 Antiviral Assay against hypochlorite in isotonic saline(•-% infection of cells relative to no virus controls, ▪-Cell number).

The cytotoxicity of this hypochlorite formulation against human lung alveolar cells was determined using the A549 cell line (Figure 4). Direct cell exposure in the presence of organic load generated cytotoxic results above 0.21 mM, a CC_50_ value of 1.57 mM and almost total cell death above 7 mM. Removing organic load increased the sensitivity of the cells to hypochlorite 3-fold. In this test, the first cytotoxic responses were seen at 0.1 mM, a CC_50_ of 0.5 mM, and the greatest extent of cell death above 3.5 mM.

**Figure 4.**
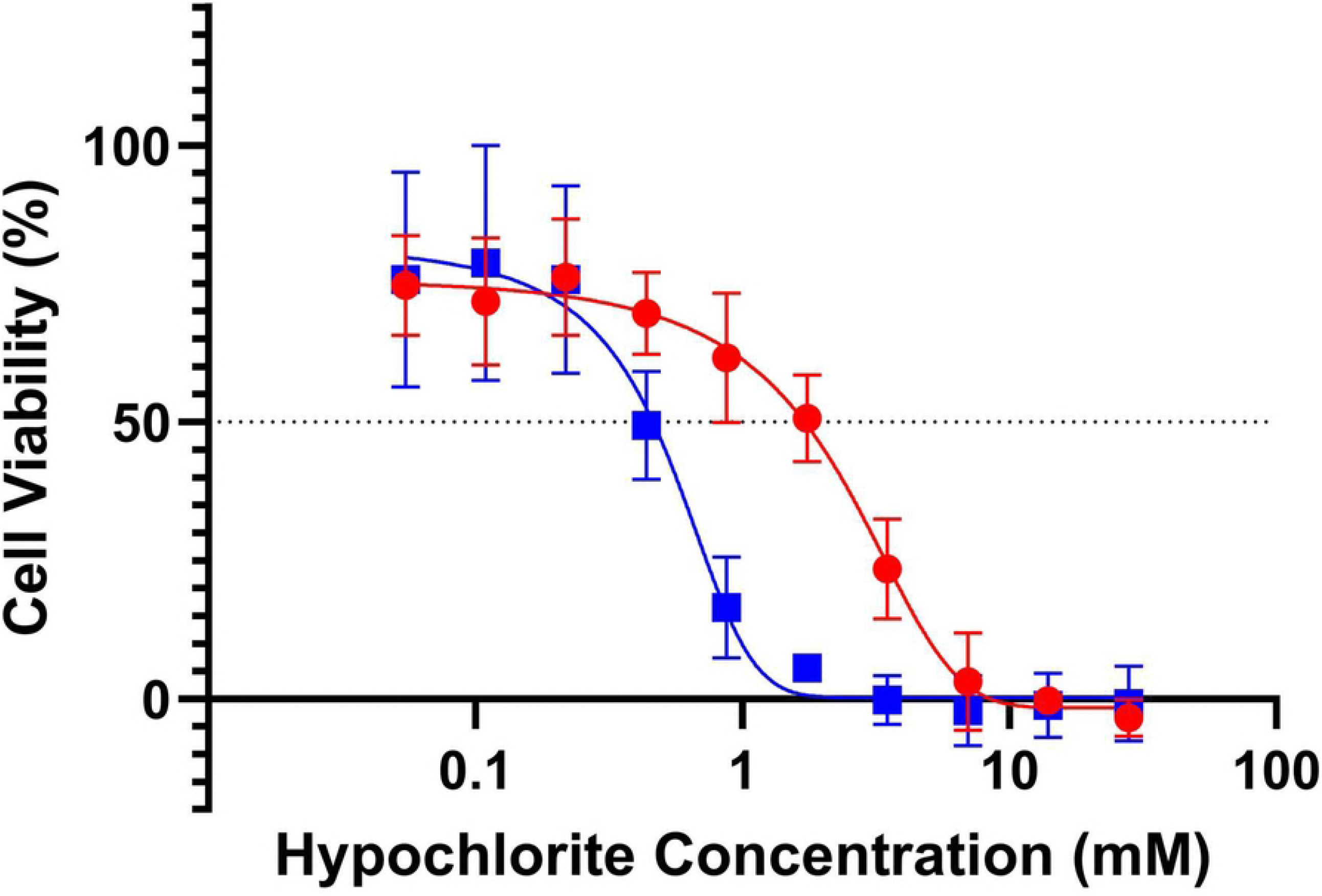
A549 viability when directly exposed to hypochlorite in isotonic saline for 5 minutes. (• – organic load, ▪ - no organic load)

### The elimination of SARS-CoV-2 by hypochlorite in saline increased viability of infected cells

Figure 5 shows the results of investigating cell viability 96 hours post infection with SARS-CoV-2. Pre-treatment of the virus for 5 minutes with hypochlorite in saline showed an immediate inactivation of virus infection of VeroE6/TMPRSS2 cells, demonstrating functional elimination of the virus and an amelioration of cell death. At 1.77 mM 50% of cell viability was preserved, and 100% viability was reached at concentrations above 2.86 mM.

**Figure 5.**
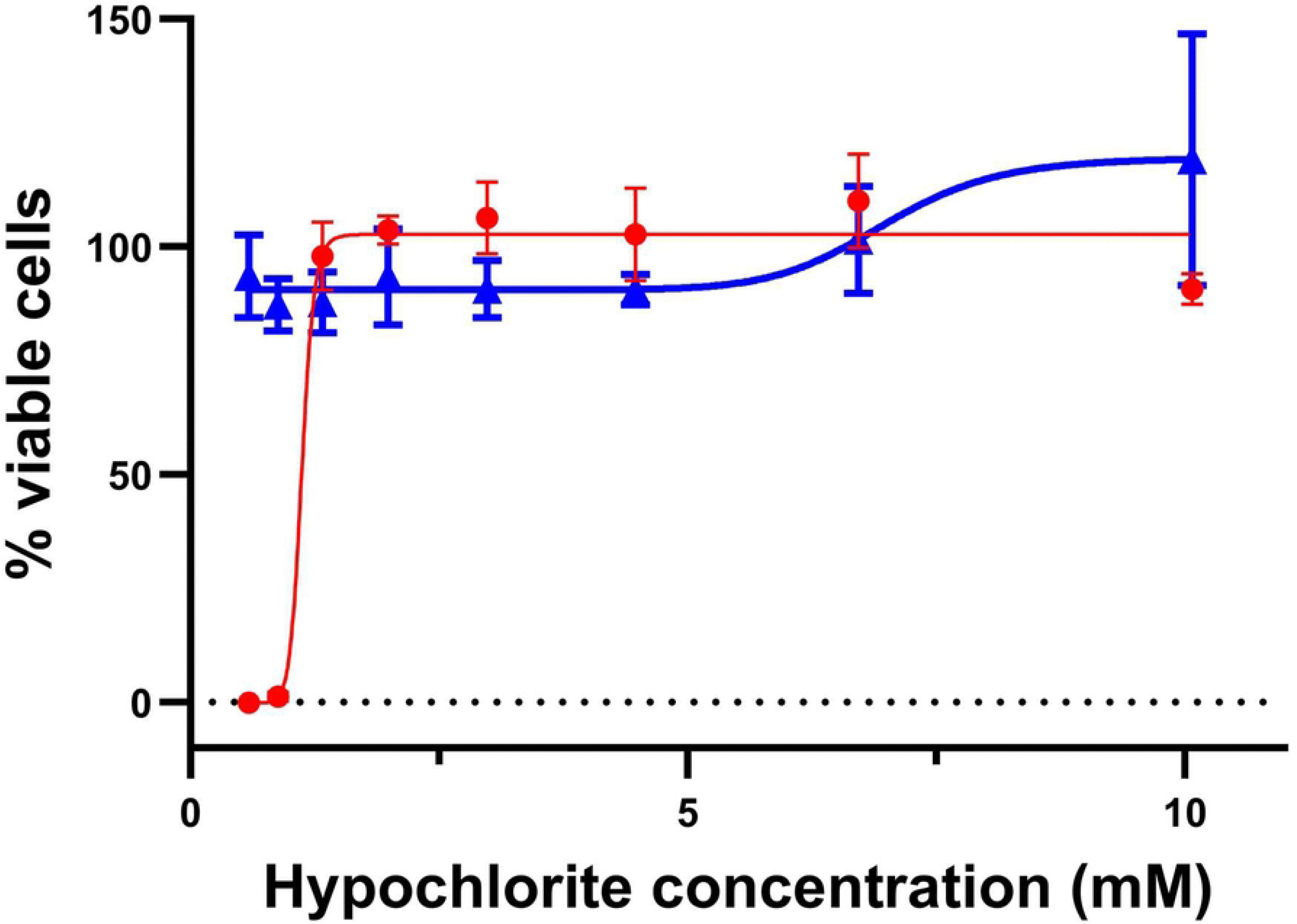
Ability for hypochlorite in isotonic saline to rescue cell viability by pre-treating viral particles before infection, followed by 96 hour incubation % viability is relative to virus and media controls (▴: % viable cells, no virus. •: % viable cells infected with treated virus).

Figure 6 shows the viability response profile after 96 hours of infection whilst being treated with remdesivir. As expected, the antiviral drug was capable of preserving cell viability when utilised in concentrations above 1 µM, showing a 50% inhibition of virus infections at 2.4 µM and reaching maximal virus inhibition above 7 µM. However, there is a noted decrease in viability of treated cells at higher concentrations showing that the survival benefit is lost at concentrations above 10 µM.

**Figure 6.**
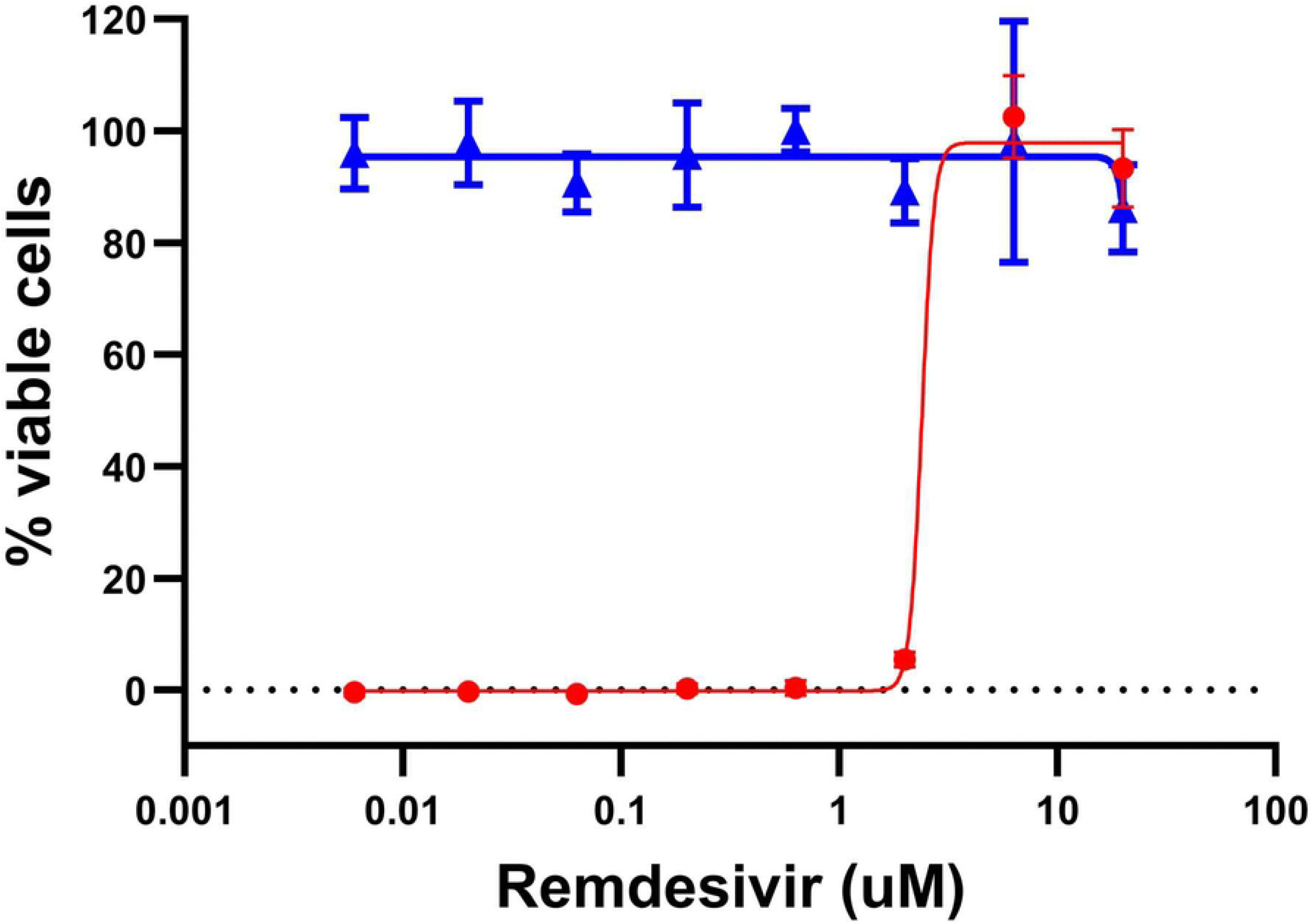
SARS-CoV-2 Antiviral Assay against remdesivir 96 hours post-infection, % viability is relative to virus and media controls controls (▴: % viable cells, no virus. •: % viable cells infected with treated virus).

## Discussion

This is the first example of a defined concentration of sodium hypochlorite capable of disabling SARS-CoV-2 without harming cells derived from respiratory epithelium. The consequence of this is that airborne droplets of hypochlorous acid within this concentration window should render virus unable to infect, whilst not inducing damage in the buccal cavity.

Approaches to the decontamination of areas of high bacterial and viral load have included topical sterilisation and also fumigation. For the latter approach, favoured fumigation agents have included peracetic acid, hydrogen peroxide or formaldehyde (14). Whilst these agents are effective, they are also corrosive and highly toxic.

Recent studies have used hypochlorite as a fumigation agent to reduce nosocomial infections and the transmission of infectious agents in a hospital setting (15). Where effective elimination of bacterial contaminants in both air and surface samples in areas within the hospital deemed high risk were reported (15, 16). Aerosolised sodium hypochlorite was capable of reducing the titre of noroviruses by more than 99% (17).

Our results revealed concentrations between 0.6 mM and 10 mM could reduce the infectivity of SARS-CoV-2 by up to 100%. At this concentration we found minimal adverse effect upon the viability of respiratory cells. Together these findings indicate a formulation at similar concentrations would be a capable fumigant, eliminating the presence of any viral pulmonary infective agents present.

Work by Sastre et al. investigated the effects of direct inhalation of nebulised commercial hypochlorite formulations used for cleaning and disinfection (18). They identified that concentrations 100 times those used here were tolerated in humans, showing no acute medical complications, with the main consequence being a noted reduction in breathing capacity (18). Showing that concentrations at 7 mM or below should be tolerated by the respiratory tract. This suggests individuals could be present during the fumigation process, which is supported by limited anecdotal evidence without apparent damage to the health of those exposed (19).

Controlled reduction in the transmission of airborne viruses is dependent on factors including vaccination of uninfected individuals, the use of physical barriers such as masks or the isolation of infected persons. Whilst these approaches are useful in reducing the R number, they are flawed. Masks lose their effectiveness with time as they absorb water vapour from exhaled breath and rely upon proper use by the individual. Isolation requires identification of individuals with the virus before they display symptoms, and vaccination requires development and testing of a specific and effective vaccine (20, 21).

Our results, along with the work of others would suggest the further means of reducing transmission could be the use of fumigation with a hypochlorite in saline solution provided the formulation is within defined limits (15).

This could be extended to a more direct method of pulmonary application, via the nebulisation of sodium hypochlorite in saline as either a prophylactic to airway infection, or to reduce the pathogen load within the patient’s airways. This formulation has a proven record of eliminating virus and bacteria, regardless of gram-status (22), and the current publication demonstrates that this could prove tolerated by the respiratory tract.

## Conclusion

Aerosolised solutions of hypochlorite at defined concentrations in saline could show benefits in reducing the transmission of viruses by the airborne route. Moreover, those suffering from viral or bacterial lung infections could benefit, due to multiple mechanisms of action. Firstly, the source of the infection will be eliminated, aiding the host immune system and any other efforts made to cure or prevent the infection. In addition, evidence suggests hypochlorite can reduce inflammation (3, 22), and as such, reduce the intensity of inflammatory damage done to host tissue, as well as reduce the likelihood of fatality in lung infections (23).

## Acknowledgments

Thanks go to Charlotte Bray for sound-boarding the writing of the paper.

## Notes

### Competing Interest Statement

The authors have declared no competing interest.

